# Horizontal Filaments of *Helicobacter pylori* CTP Synthase

**DOI:** 10.64898/2026.11.28.769840

**Authors:** Xiaojie Bao, Liang Xu, Chen-Jun Guo, Ji-Long Liu

**Affiliations:** School of Life Science and Technology, ShanghaiTech University, Shanghai, China

**Keywords:** CTP synthase, *Helicobacter pylori*, cryo-EM, protein polymerization, disulfide bond, pH-responsive, host-adaptation

## Abstract

CTP synthase (CTPS) polymerizes into filaments across species, yet the structural diversity of this higher-order assembly during pathogen-host adaptation remains poorly understood. Here, cryo-EM structures of *Helicobacter pylori* CTPS (HpCTPS) from East Asian isolates reveal horizontally oriented filaments stabilized by GAT domain residues through disulfide and π–π interactions. Protruding residues His423 and Cys407 anchor the filament architecture, while regulatory substrate-binding modes mirror eukaryotic traits. In the CTP-bound state at suboptimal pH, HpCTPS tetramers adopt both diagonal and filament architectures, diverging from eukaryotic CTPS in lacking the non-canonical CTP site. Comparative analysis with human CTPS1 (hCTPS1) identifies a flexible GAT-domain “wing” suitable for selective targeting. These findings establish HpCTPS as an evolutionary intermediate that reconciles bacterial enzymatic efficiency with host-adaptive metabolic regulation, offering a structural framework for antibacterial drug design.

## Introduction

CTP synthase (CTPS) is an essential metabolic enzyme that catalyzes the ATP-dependent amination of UTP to CTP, the final and rate-limiting step in pyrimidine nucleotide biosynthesis [1, 2]. Beyond its catalytic role, CTPS has emerged as a paradigm for enzyme regulation through higher-order assembly [3, 4]. In species ranging from bacteria to humans, CTPS tetramers polymerize into filamentous structures, termed “cytoophidia”, in response to nucleotide ligands, glutamine, and cellular metabolic cues [5–13]. Cytoophidia have been linked to enzyme activity regulation, prolongation of protein half-life, and cellular stress responses [6, 9–13]. Structural studies of CTPS from *Escherichia coli*, *Drosophila melanogaster*, and humans have revealed conserved tetrameric building blocks and distinct assembly axes, establishing a framework for understanding CTPS polymerization across evolution [6, 8–13].

Despite this progress, several fundamental questions remain unresolved. First, what rules govern CTPS filament architecture diversification among bacterial species, particularly those occupying specialized ecological niches? Most structural insights derive from model organisms grown under laboratory conditions, leaving the adaptive potential of CTPS polymerization largely unexplored. Second, what is the structural and regulatory relationship between prokaryotic and eukaryotic CTPS filaments? While eukaryotic CTPS isoforms share conserved ligand-binding sites and assemble via the GAT domain interface, bacterial CTPS exhibit distinct interaction modes, reflecting separate evolutionary trajectories.

*Helicobacter pylori*, a Gram-negative bacterium that colonizes the human gastric mucosa, offers a unique system to address these questions. As a host-restricted pathogen, *H. pylori* has evolved under strong selective pressure to maintain metabolic efficiency while adapting to the acidic, nutrient-variable gastric niche [14]. Although decades of research have identified key bacterial virulence factors and their roles in gastritis, peptic ulcer, and gastric cancer [14–21], most studies focus on pathogenic mechanisms, with metabolic enzymes of the bacterium itself receiving comparatively little attention. *H. pylori* CTPS (HpCTPS) shares modest sequence identity with both *Escherichia coli* and human orthologs, raising the possibility that it occupies an intermediate evolutionary position [22, 23]. Preliminary biochemical data suggest that HpCTPS forms filaments distinct from known bacterial assemblies, but the structural basis and functional consequences of this behavior remain unknown.

Here, we present cryo-electron microscopy (cryo-EM) structures of HpCTPS under both substrate- and product-bound states, revealing a horizontally oriented filament architecture unprecedented among CTPS orthologs. This assembly is stabilized by disulfide bonds and histidine π–π interactions mediated by protruding residues Cys407-Cys407 and His423-H423 in a segment unique to *H. pylori*. HpCTPS retains a prokaryotic catalytic core while acquiring eukaryotic-like features, including a regulatory GTP-binding site. In the product state, HpCTPS tetramers adopt multiple assembly modes, including both diagonal stacking and filament complexes in pH8, and lack the non-canonical CTP site found in eukaryotes. Comparative analysis with hCTPS, *Escherichia coli* CTPS (EcCTPS), *Drosophila melanogaster* CTPS (DmCTPS) identifies the flexible GAT-domain “wing” as a potential selective antibacterical drug target. These findings establish HpCTPS as an evolutionary intermediate that reconciles bacterial enzymatic efficiency with host-adaptive metabolic regulation, providing a structural framework for understanding pathogen adaptation and drug resistance.

## Results

### HpCTPS filaments adopt a novel architecture and direction

We found that the filament assembly mechanism of HpCTPS is distinct from any assembly model identified to date (Fig 1, 2A). By analogy to the letter “X” written in standard stroke order, the arrangement of its strokes following mirror-image rotation closely resembles the conformation of individual monomers within the CTPS tetramers. Intriguingly, the assembly axis of HpCTPS filaments lies in the horizontal plane, corresponding to an approximately 90°-110° spatial offset relative to the canonical assembly axes of other CTPS orthologs. The interaction interface maps to the flexible region of the GAT domain. Notably, incubation with distinct ligands does not alter the assembly direction of HpCTPS filaments. The functional consequences of filament assembly and disassembly vary across species, as does the corresponding regulation of enzymatic activity.

**Fig 1.**
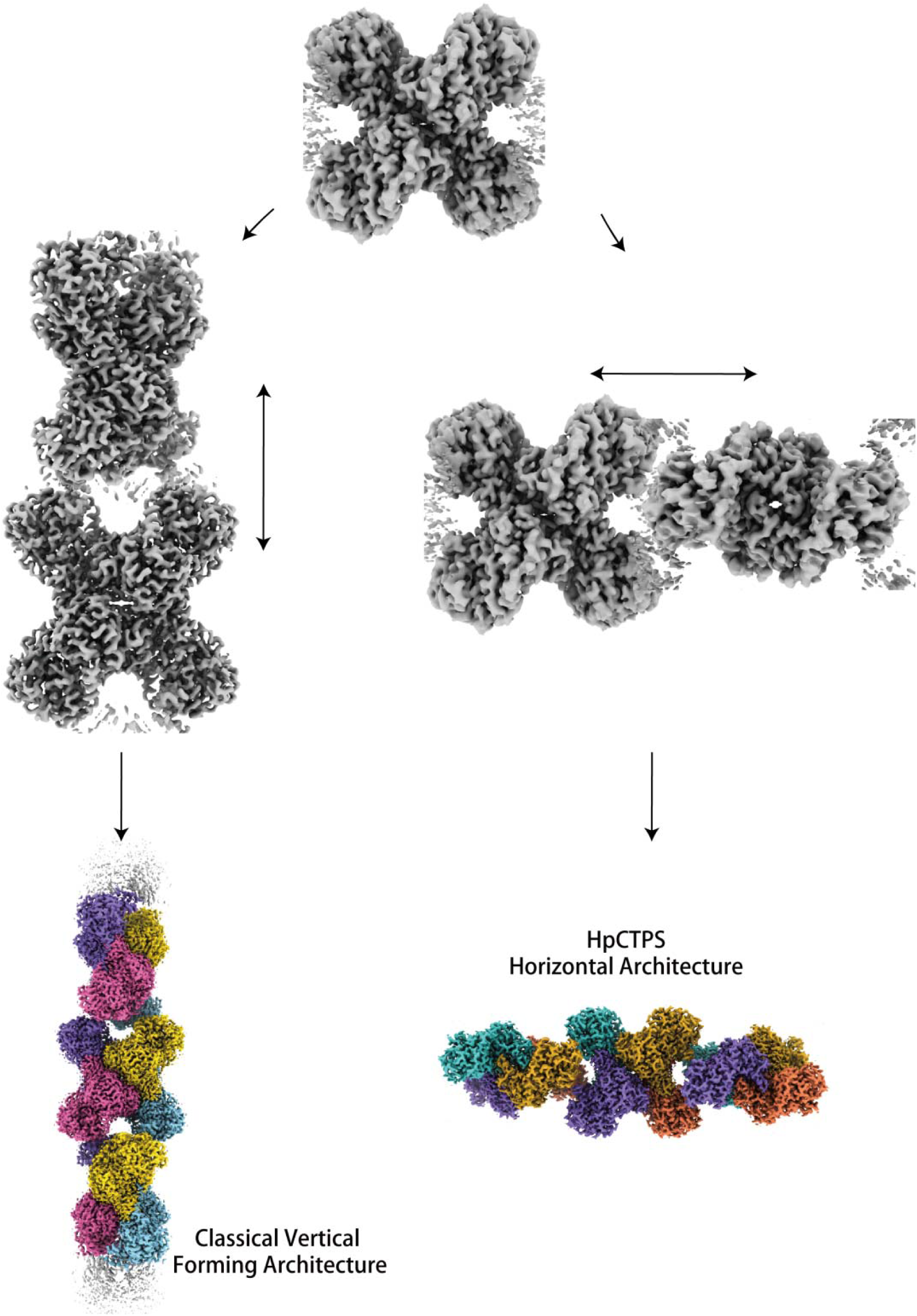
HpCTPS filaments show novel architecture. Extending direction comparison of CTPS filament. Classical forming direction is stack vertically. EcCTPS, DmCTPS, and hCTPS assemble longitudinally obey the classical direction. HpCTPS assembles along the horizontal plane.

The *H. pylori* 98-10 strain is the ancestral strain of all East Asian isolates and shares high sequence conservation with African (J99) and European (26695) isolates [22]. Two-dimensional class averages of cryo-EM images revealed that HpCTPS tetramers assemble into filaments with the filament axis lying in the horizontal plane (Fig 2A). Helical reconstruction of HpCTPS incubated with UTP, ATP, GTP, and the glutamine analog 6-diazo-5-oxo-L-norleucine (DON) yielded a density map at 2.6 Å resolution (Fig 2B-C). The filament is assembled from stacked tetramers, with each helical unit twisting by ∼74°, and rising by ∼97 Å (Fig 2B-C). The inter-tetramer interface resides within the flexible region of the GAT domain (Fig 2C).

**Fig 2.**
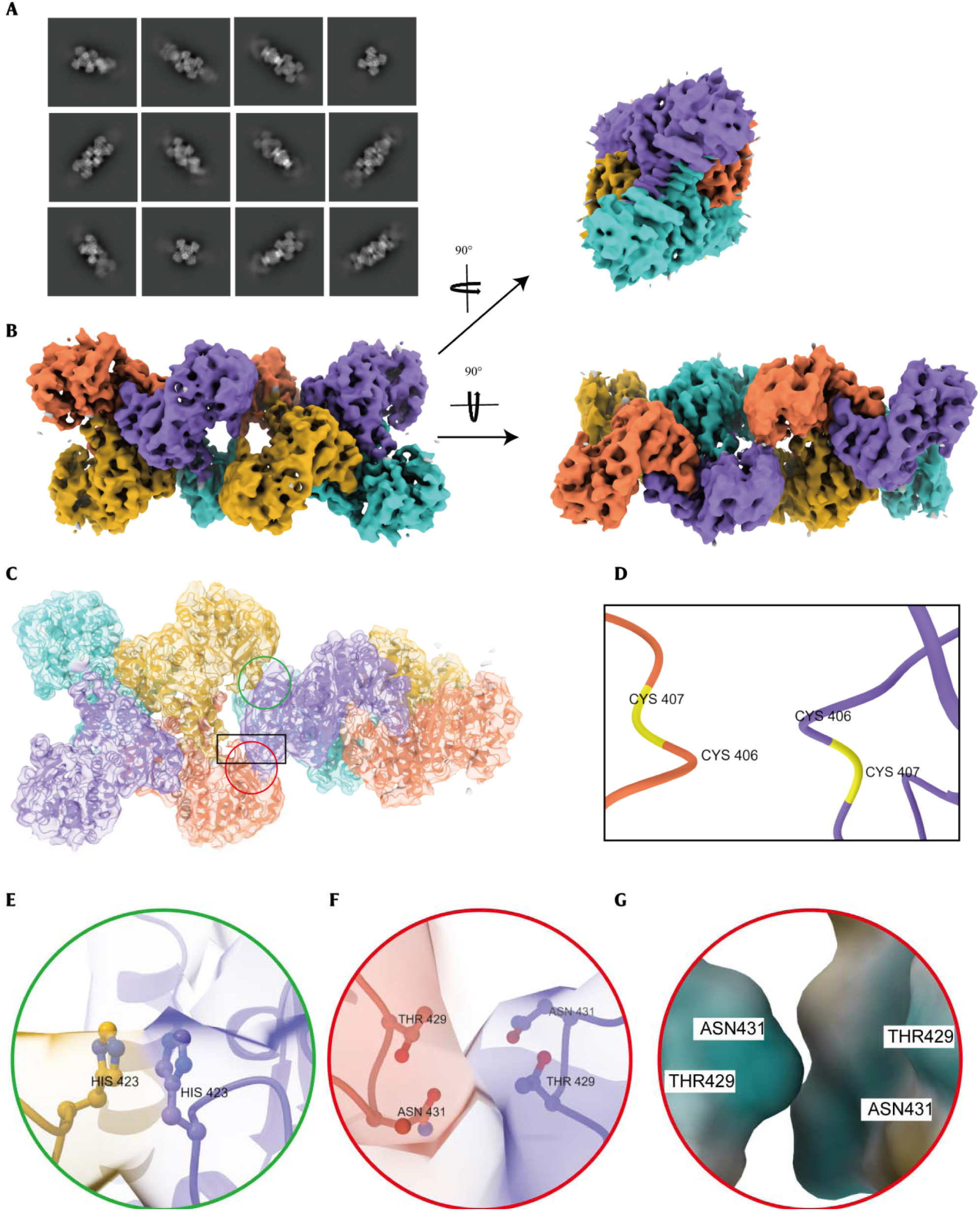
Cryo-EM structure of substrate-bound HpCTPS filament. (A) 2D classfication of HpCTPS filament selected in view of the CryoSPARC. (B) Cryo-EM structure of two substrate-bound HpCTPS tetramers. (C) The models of filament assembly contacts between tetramers are formed by two kinds interaction interfaces, each with two groups. Zoomed-in views of the circles in (C) showing the disulfide zone (Cys406, Cys407) (D) and π-π stacking interaction (His423) (E) of adjacent monomers. One set of residue interactions is unique to the 98-10 sequence of East Asian populations. (F-G) Zoomed in view of the red circle shows residues Asn431 and Thr429 between two monomer results a local hydrophilic region.

Adjacent tetramers are stabilized by two pairs of cysteine disulfide crosslinks and two pairs of histidine-mediated π–π interactions(Fig 2D-E). Negative-stain EM showed that the C406A mutant self-assembled into filaments under both acidic and weakly alkaline conditions, whereas wild-type, H423A, and C407A did not form obvious filamentous structures, confirming that the disulfide bond involves C407 rather than C406. We therefore propose that His423 and Cys407 from one monomer interact with the equivalent residues of the corresponding monomer in an adjacent tetramer (Fig 2D-E). His423 and Cys407 are conserved across *H. pylori* strains, suggesting that other strains may also assemble filaments through these residues.

Asn431 and Thr429 together form a local hydrophilic patch (Fig 2F-G). Whether such localized hydrophilic surfaces function as specific recognition motifs, capable of inducing or stabilizing distinct bound conformations, or of preventing weak local hydrogen-bond networks between tetramers, remains to be explored. In summary, these structural details suggest that π–π interactions and disulfide crosslinks cooperatively stabilize filament formation, defining an HpCTPS-specific assembly code.

### Substrate-bound structure reveals conserved nucleotide pockets and a regulatory GTP site in HpCTPS

The 2.6Å resolution map of substrate-bound HpCTPS enabled atomic modeling of ADP, 4-phospho-UTP (4-Pi-UTP), GTP, and DON (Fig 3A-B). The binding modes of ADP and 4-Pi-UTP closely resemble those of hCTPS and DmCTPS but differ from that of EcCTPS (Fig 3B). The triphosphate group of ADP is stabilized by hydrogen bonds with Gly18, Lys19, Gly20, and Glu304, while the base is anchored by Thr240 and Thr242 (Fig 3C). Lys19 is broadly conserved, and residues 18-20 position the β-phosphate for phosphate transfer. Notably, Lys41 is essential for 4-Pi-UTP recognition and phosphate transfer, although a potential role in ATP stabilization cannot be excluded (Fig 3D).

**Fig 3.**
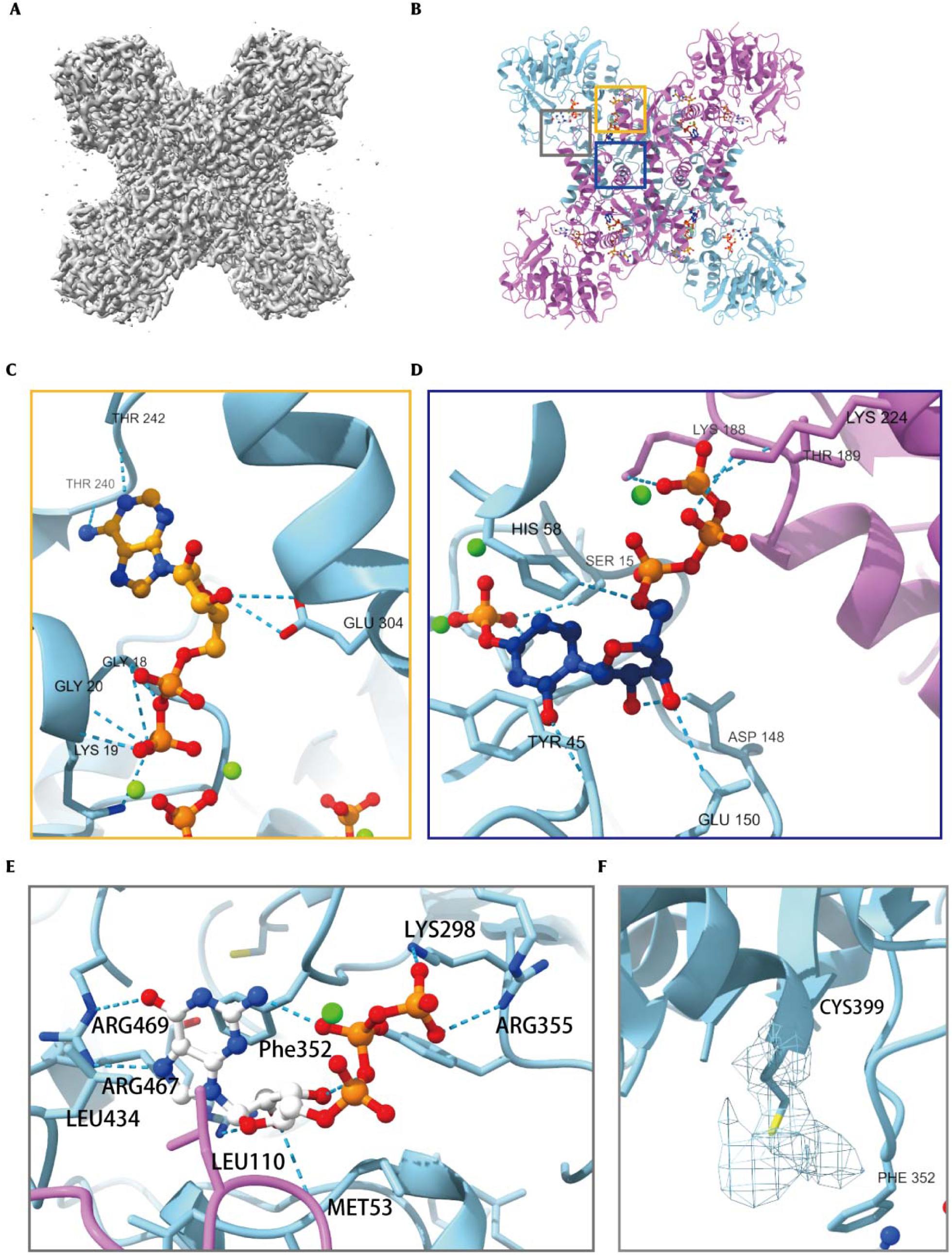
Ligand binding modes of substrate-bound HpCTPS. (A-B) 2.60-Å resolution Cryo-EM structure of CTPS1 bound to GTP, ATP, UTP, and DON. Magnesium ions(Mg^2+^) are colored green. ADP, 4-Pi-UTP amd GTP are represented by orange, deep blue and white sphere-and-stick models, hydrogen bonds are shown as blue dashed lines. Water molecules are shown as red spheres in all panels. Zoomed-in view of the orange and deep blue box shows the ADP (C) and 4-Pi-UTP(D) binding sites in AL domain. ATP and UTP have become ADP and phosphorylated UTP in model. Zoomed-in view of the black box in (E), showing GTP binding site. Density of DON combined with residue Cys399 almost in the same zone. (F) Residues interacting with ligands are indicated.

A previously uncharacterized GTP-binding site was identified at the interface between the GAT and AL domains (Fig 3E). Previous studies implicated several residues in the allosteric regulation of GTP, including Phe50 and Leu444 of DmCTPS, Leu109 of EcCTPS, and Arg 359 of *Lactococcus lactis* CTPS (LlCTPS) [24]. The corresponding residues in HpCTPS (Leu110, Leu434, Met53, and Arg355) all directly contact GTP in our model. GTP is anchored by hydrogen bonds, electrostatic interactions, and a π–π stacking interaction between the guanine base and Phe352 (Fig 3E). Phe352, Leu434, and a leucine residue from an adjacent monomer form a ligand-induced hydrophobic pocket that discriminates and stabilizes the guanine moiety. DON covalently binds to the glutamine site via Cys399 (Fig 3F).

In addition, Lys19, Lys41, Asp73, and Glu150 contribute to the coordination of GTP and two Mg²⁺ ions [25, 26]. The syn glycosidic torsion angle of GTP is identical to that observed in DmCTPS. Phe352 of HpCTPS adopts a conformation identical to Phe373 in DmCTPS and the equivalent residue in hCTPS, implying a conserved mechanism for glutamine hydrolysis and ammonia channeling upon GTP binding.

### hCTPS1 shares HpCTPS-like GTP-dependent filament logic

Given that *H. pylori* is the only bacterium known to survive and colonize in the acidic stomach environment for extended periods, we asked whether HpCTPS more closely resembles hCTPS than other bacterial CTPS. hCTPS1 assembled into filaments in the presence of ATP, UTP, GTP, glutamine, and Mg²⁺ (Fig 4A). As in many eukaryotic CTPS, hCTPS1 filaments adopt a helical arrangement in the substrate state, with a tetramer as the basic structural unit (Fig 4B). The substrate-state hCTPS1 tetramer structure was resolved at 2.58 Å. The helical rise is ∼102 Å and the twist angle is ∼65°.

**Fig 4.**
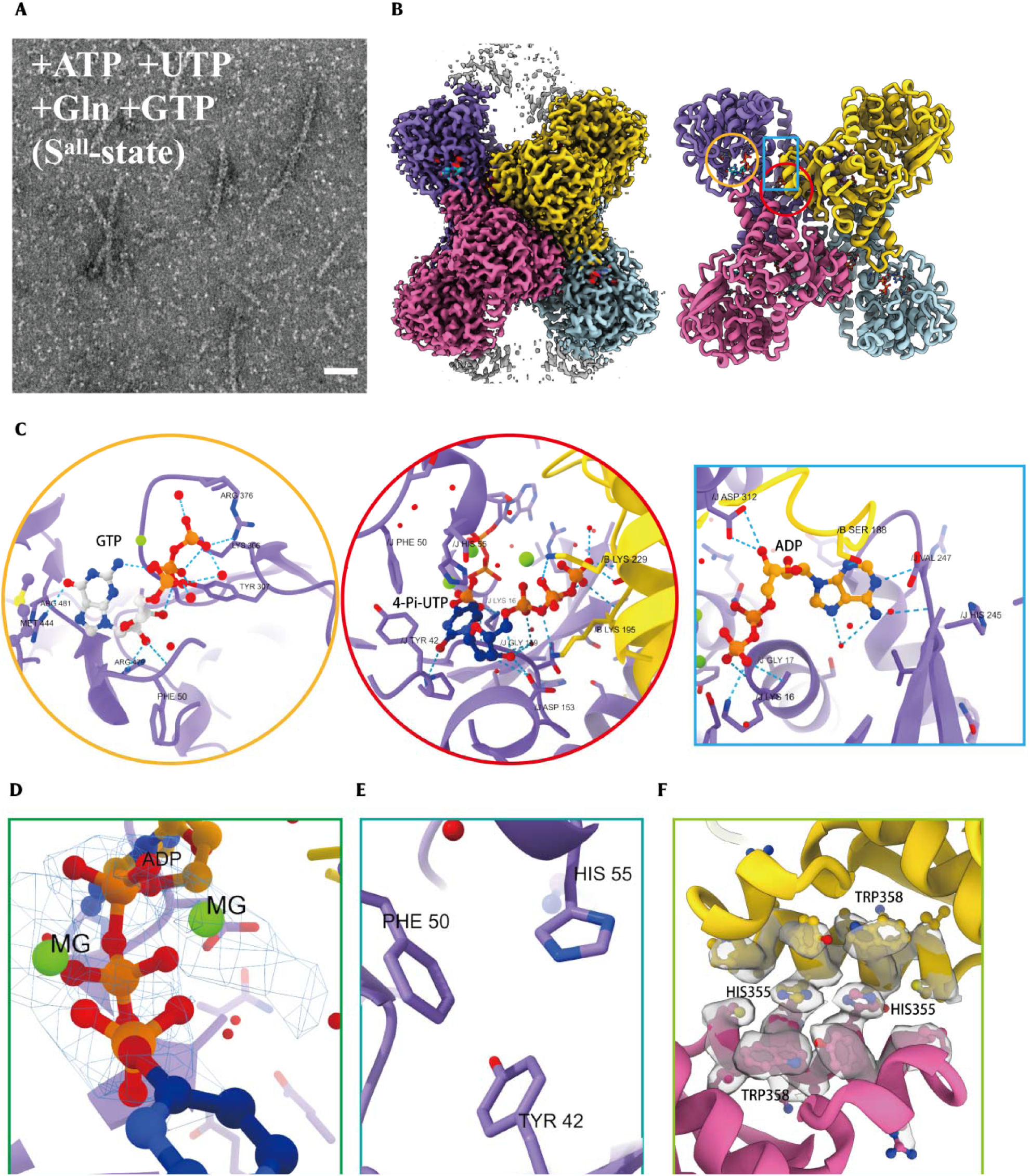
Ligands binding modes of hCTPS1 structure is in substrates-bound conformation. (A) Negative-stain EM micrograph of human CTPS1 incubated with substrates. Scale bar, 50 nm. (B) Overall structures of substrate-bound hCTPS1 tetramer model. (C) Zoomed-in view of the boxes in (B) showed the GTP (orange) binding site in GAT domain, ATP (blue) and UTP (red) binding site at AL domain. ATP and UTP have completed dephosphorylation and phosphorylation. (D) Two magnesium ions participated in phosphate transfer. (E) The interactions of conservative residues (Phe50, Tyr42 and His55) may contribute to the the ammonia tunnel with stability. (F)The models and density of the interaction interface of hCTPS1 polymers.

The GTP-binding site of hCTPS1 is strikingly conserved relative to both HpCTPS and DmCTPS. Phe373 and Leu434 from one monomer, together with Leu110 from the adjacent monomer, form a hydrophobic pocket that accommodates the guanine base (Fig 4C). The binding modes of ADP and 4-Pi-UTP follow the same hydrogen-bonding logic as in HpCTPS (Fig 4C). Multiple hydrogen bonds and hydrophobic interactions stabilize hCTPS1–nucleotide complexes.

In the AL domain, two Mg²⁺ ions are associated with the β-phosphate-bound ADP, although their precise catalytic roles remain to be defined (Fig 4D). Phe50, His55, and Tyr42 of hCTPS1 form mutually stabilizing aromatic interactions that support the ammonia-channel architecture; analogous interactions in DmCTPS are thought to stabilize the ammonia channel upon DON/Gln and GTP binding (Fig 4E). The distances between Phe50 and His55, Phe50 and Tyr42, and His55 and Tyr42 are 5.14 Å, 5.0 Å, and 4.9 Å, respectively, consistent with π–π stacking. The residue corresponding to Phe50 in HpCTPS is Met53, suggesting that hydrophobicity, rather than aromaticity *per se*, is the conserved principle (Fig 4E). Inter-tetramer stacking in hCTPS1 is mediated by His355–Trp358, consistent with previous studies (Fig 4F). The conformational selectivity and GTP-recognition residues are conserved across hCTPS1, HpCTPS and DmCTPS, as is the density for two Mg²⁺ ions in substrate-bound CTPS structures [25, 26].

### CTP-bound HpCTPS samples multiple assembly modes and a more open conformation

In the presence of CTP, Mg²⁺, and DON at pH8, HpCTPS formed filaments, and 2D classification revealed multiple polymeric architectures (Fig 5A-B). In addition to the canonical horizontal filament, we observed a diagonal arrangement in which one monomer from each of two tetramers forms the primary contact (Fig 5B). These assemblies were too rare or heterogeneous for high-resolution reconstruction, but their presence indicates that the accessible filament landscape of HpCTPS is broader than that of DmCTPS, hCTPS, or EcCTPS. A 6Å resolution density map of the product-state HpCTPS tetramer revealed a more open conformation compared with the substrate-bound state, consistent with the substrate-to-product transition reported for DmCTPS and hCTPS (Fig 5C). Inter-tetramer contacts involve AL domain residues 255–275 and GAT-domain residues 391–409, 334– 338, and 355–361.

**Fig 5.**
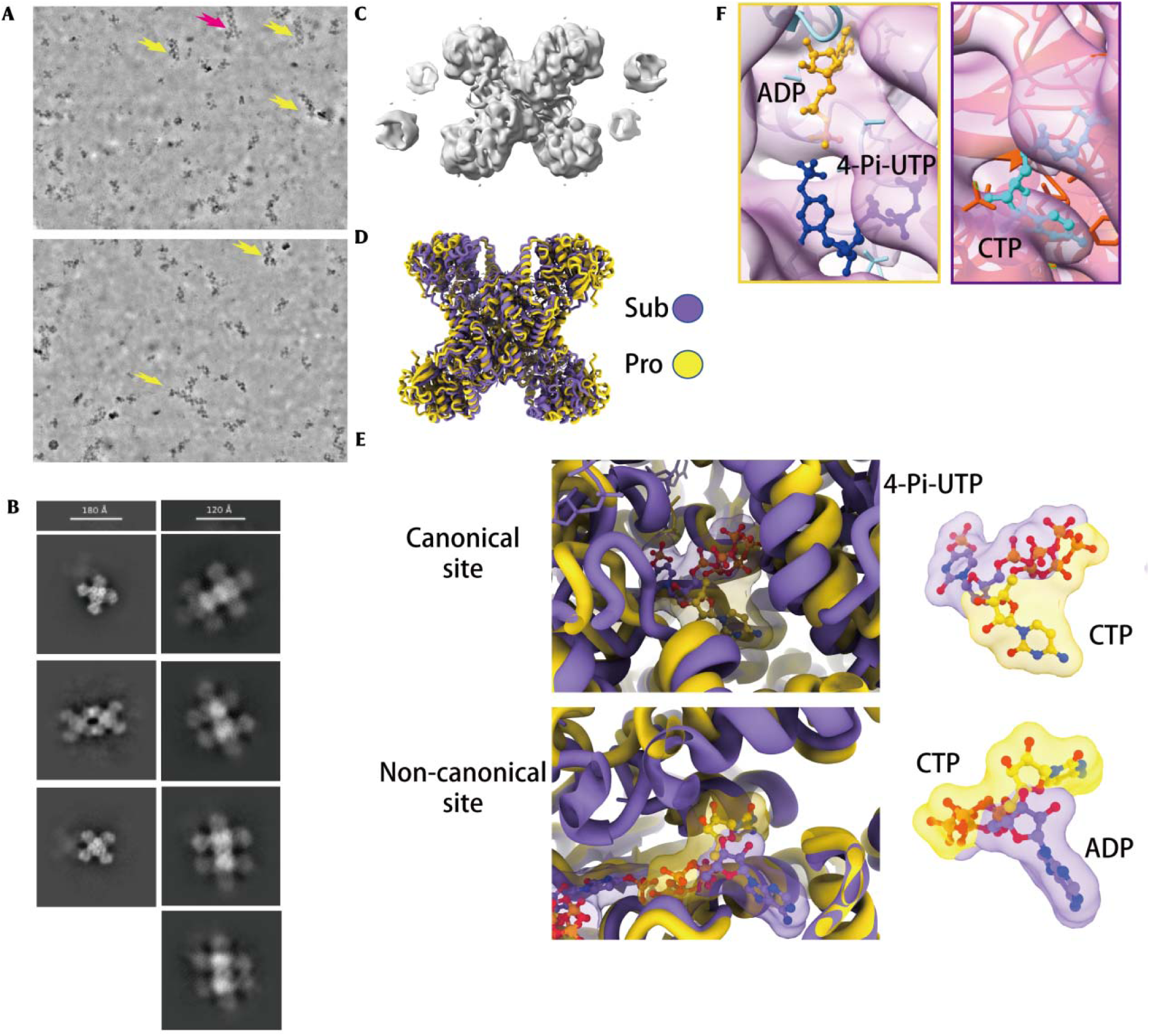
Multiple assembly modes of product-bound HpCTPS. (A) Cryo-electron micrographs of short HpCTPS filaments under CTP and DON condition. The micrographs have been optimized using algorithms to remove noise. (B)Several representative 2D class averages of the hCTPS1 filament are selected in view. Two kinds of orderly aggregation. (C) 5.2-Å cryo-EM structure of HpCTPS bound to CTP. (D) Comparison of hCTP1 binding pockets among incubated under substrates(purple) and products(yellow), with the corresponding Protein Data Bank (PDB) codes 27nf and 9vmm. (E) Zoom views show the ligands in the canonical and non-canonical binding site. The ligands bound in the same pockets share the common phosphate backbone, while the base head point in different spatial directions. (F) The density of HpCTPS under CTP condition shows no CTP density in non-canonical site, with the corresponding Protein Data Bank (PDB) codes 26lj. The canonical shows the density of one CTP compared with the model of EcCTPS bound with CTP, with the corresponding Protein Data Bank (PDB) code 8i9o.

To identify the CTP-binding site, we superimposed the two condition-specific hCTPS1 models. The phosphate groups of 4-Pi-UTP and ADP occupy positions nearly identical to those of CTP at both the canonical and non-canonical sites, whereas the base moieties display markedly different orientations (Fig. 5D–E). Comparative modeling showed that the non-canonical site observed in eukaryotes is not occupied by CTP in HpCTPS. Instead, CTP fits the canonical site modeled from the EcCTPS product state, suggesting that HpCTPS retains a simplified, possibly single-site, product-regulation mode (Fig. 5F). Notably, the tetramer arrangement in the product state remains more similar to eukaryotic CTPS than to EcCTPS, indicating a distinct evolutionary trajectory.

### HpCTPS bridges prokaryotic architecture and eukaryotic-style regulation

Cross-species structural comparisons revealed that hCTPS1 and DmCTPS are highly conserved in both monomer and filament architecture, whereas prokaryotic and eukaryotic CTPS differ substantially in global topology and GAT-domain conformation (Fig. 6A–B). The horizontal assembly of HpCTPS filaments depends on a protruding peptide segment containing His423 and Cys407, especially H423, both of which are absent in DmCTPS, hCTPS, and EcCTPS (Fig. 6C). In eukaryotes, this peptide is shorter and folds inward upon GTP binding (Fig. 6C).

**Fig 6.**
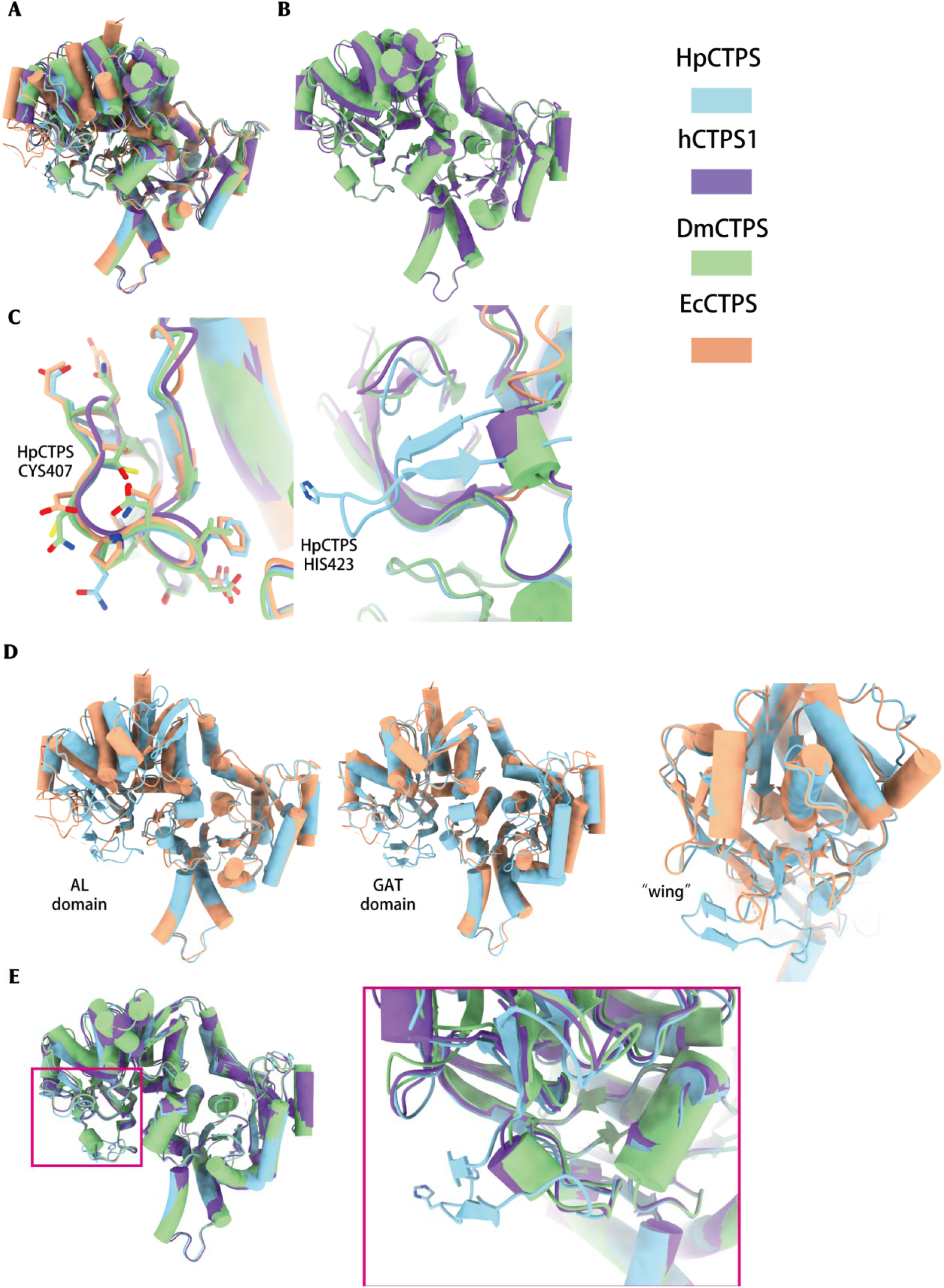
Structural comparison of HpCTPS structure bound with substrates among organisms. Tetramer models of HpCTPS bound with substrates, hCTPS1 bound with substrates, Drosophila CTPS (DmCTPS) bound with substrates and *Escherichia coli* CTPS (DmCTPS) bound with CTP are colored in skyblue, purple, green and orange, respectively with the corresponding PDB codes 26lj, 27nf, 7dpw, and 8i9o. (A) Structural comparison between HpCTPS monomer, hCTPS1 monomer and DmCTPS monomer in substrate-state, and EcCTPS monomer in product state. (B) Structural comparison between hCTPS1 monomer and DmCTPS monomer. (C) Residues comparison between four models located at residue Cys407 and His423 of HpCTPS. (D) Structural comparison of AL domain and GAT domain among HpCTPS in s-state and EcCTPS in p-state. The wing structure in GAT domain showed conservative structure. (E) Structural comparison between HpCTPS, hCTPS1 monomer and DmCTPS monomer in s-state. Zoomed in view of pink box show the difference and unique wing structure of HpCTPS among CTPS of eucaryon.

Despite differences in ligand occupancy, the substrate-state HpCTPS structure aligns well with the product-state EcCTPS structure across both AL and GAT domains, with pronounced conservation in the flexible “wing” region of the GAT domain (Fig. 6D). HpCTPS features a shortened ligand-binding loop in the AL domain, which weakens ligand-binding affinity and renders the catalytic site a less favorable drug target. In contrast, the GTP-binding site exposes a large, flexible wing surface with potential for structure-based inhibitor design (Fig. 6E).

Together, these data show that HpCTPS retains a core prokaryotic tetramer architecture while acquiring host-like ligand sensing, pH responsiveness, and GAT-domain-mediated filament regulation, representing an evolutionary intermediate between bacterial and eukaryotic CTPS.

## Discussion

The filamentation of CTPS has emerged as a paradigm for enzyme regulation via higher-order assembly, yet the structural diversity and evolutionary logic of these polymers remain incompletely understood. Our work establishes HpCTPS as a structurally and functionally distinct CTPS ortholog that bridges prokaryotic and eukaryotic assembly principles.

A central finding is the horizontal assembly axis of HpCTPS filaments, which contrasts with the longitudinal or N-terminal assembly modes of previously characterized CTPS. Using the X-shaped tetramer as the reference, CTPS tetramers assemble into filaments by stacking along distinct axes (Fig. 7). We define a right-handed coordinate system in which the z-axis is normal to the tetramer plane, the y-axis lies within the plane and corresponds to the N-terminal interaction direction, and the x-axis is orthogonal to both, spanning the horizontal plane (Fig. 7). In the frame, EcCTPS, DmCTPS, and hCTPS assemble longitudinally along the z-axis, with filaments extending normal to the tetramer plane. *Mycobacterium tuberculosis* CTPS (mtCTPS) assembles along the y-axis via N-terminal interactions [27]. HpCTPS, by contrast, assembles along the x-axis within the horizontal (x–y) plane, with its filament axis offset by ∼90°–110° from both the z- and y-axes.

**Fig 7.**
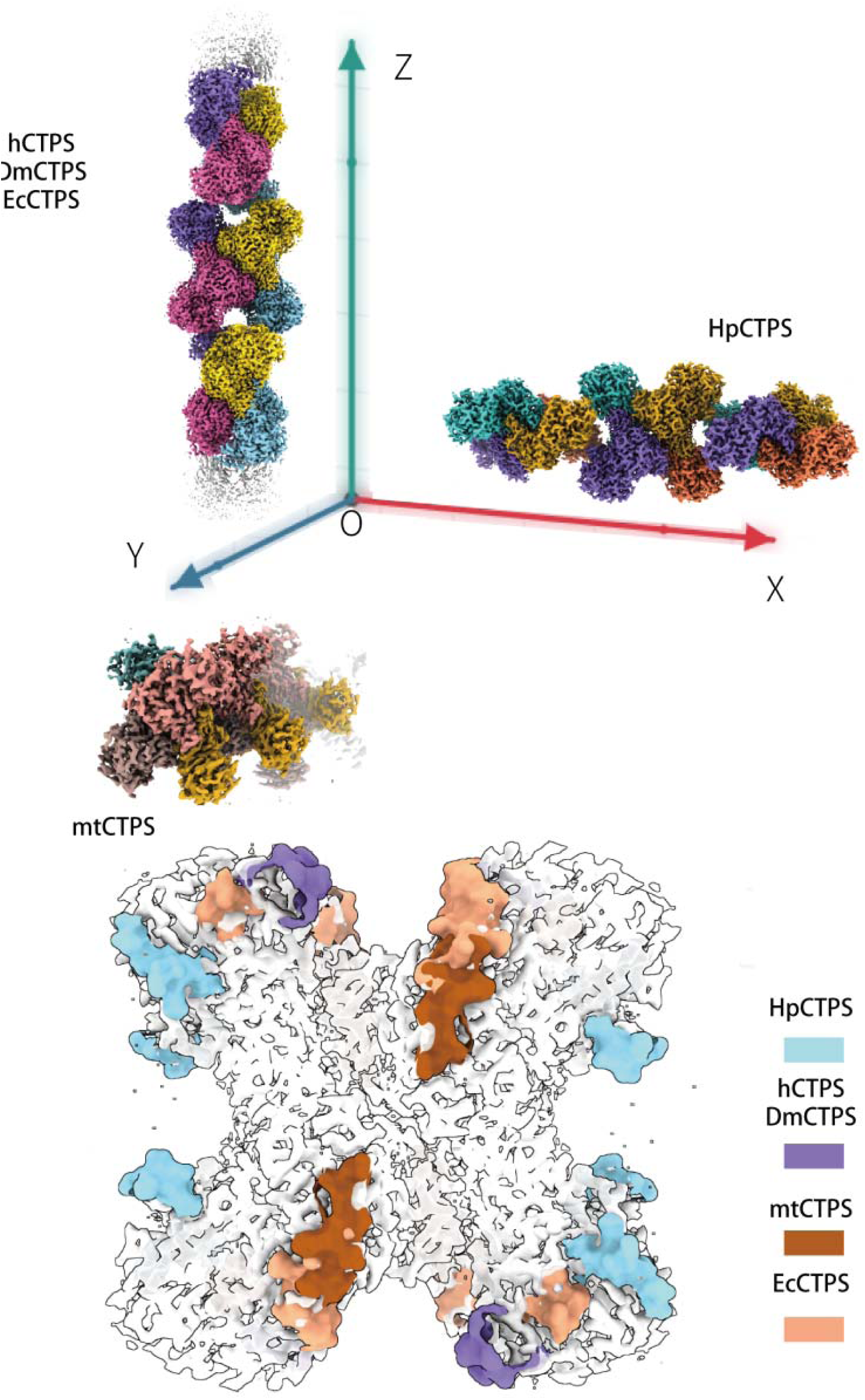
Distinct filament assembly modes across CTPS orthologs and interaction sites. A right-handed coordinate system is shown with the z-axis normal to the tetramer plane and the x- and y-axes spanning the horizontal plane. EcCTPS, DmCTPS, and hCTPS assemble longitudinally along the z-axis; mtCTPS assembles along the y-axis via N-terminal interactions; and HpCTPS assembles along the x-axis within the horizontal (x–y) plane, offset by ∼90°–110° from the longitudinal axis[27]. Lower panels show the corresponding inter-tetramer interface residues mapped onto the tetramer density, highlighting the GAT-domain interfaces of HpCTPS, hCTPS, and DmCTPS and the N-terminal interface of EcCTPS.

This reorientation is enabled by a protruding GAT-domain segment containing His423 and Cys407, which is absent in DmCTPS, hCTPS, and EcCTPS. The reliance on disulfide bonding and histidine π–π stacking suggests that HpCTPS has co-opted redox- and pH-sensitive interactions to regulate polymerization in the gastric environment, consistent with our observation that acidic pH promotes filament formation in the C406A mutant by bypassing an unknown gating mechanism that normally suppresses polymerization.

Enzyme assay demonstrated that filament assembly and catalysis are not strictly coupled in HpCTPS. At pH values mimicking non-gastric environments, wild-type HpCTPS retained residual activity, whereas the C406A mutant showed significantly reduced activity; H423A and C407A were essentially inactive (Supplementary Fig 5A). Under acidic conditions, enzymatic activity increased overall, and differences between wild-type and mutant proteins were not statistically significant (p = 0.0540) (Supplementary Fig5B). Because C406 is not among the conserved active-site residues, we propose that Cys406 acts as a gatekeeper residue: its removal permits polymerization under otherwise non-permissive conditions, which may be a characteristic feature of East Asian *H. pylori* strains. These data indicate that external pH contributes more substantially to enzymatic activity than filament assembly *per se*.

The ligand-binding architecture of HpCTPS further reflects its intermediate evolutionary position. The substrate-binding pockets for ADP, GTP, and 4-Pi-UTP are broadly conserved with eukaryotic CTPS, whereas the GTP-binding site shares key residues with both eukaryotic and prokaryotic orthologs. Notably, the non-canonical CTP-binding site observed in eukaryotes is absent in HpCTPS, suggesting a streamlined regulatory network that may reflect the metabolic constraints of this gastric pathogen. The identification of a flexible “wing” region at the exposed GAT-domain interface between tetramers offers a potential selective target for antibacterial drug development.

The multiple assembly modes observed in the product-bound state expand the known interaction repertoire of CTPS tetramers. Whereas substrate-bound CTPS structures are conserved across species, product-bound states are markedly more diverse. From an evolutionary perspective, HpCTPS exemplifies how a core prokaryotic enzyme can be repurposed through localized structural changes to meet the demands of a host-associated lifestyle. This duality, wherein conformational transitions are conserved between prokaryotes and eukaryotes, may represent a general strategy for pathogens that must balance metabolic autonomy with host mimicry.

## Methods

### Purification of protein

The HpCTPS gene was commercially synthesized by Tsingke Biotechnology Co., Ltd. (China). Protein expression construct encoded HpCTPS fused to an N-terminal SUMO tag under the control of a T7 promoter. The construct was transformed into Escherichia coli Rosetta (DE3) cells cultured at 37°C, then adding 0.1 mM IPTG to induce until logarithmic phase at 16°C for 12–16 h. Cells were harvested by centrifugation at 4,500 rpm for 12 min at 16°C and resuspended with lysis buffer (1.5 M NaCl, 50 mM Tris–HCl, 10% glycerol, 20 mM imidazole, pH 8.0). Cells were disrupted by sonication on ice for 20 min, and the lysate was clarified by centrifugation at 10,000 × g for 40 min at 4°C.

The supernatant was incubated with equilibrated nickel-affinity resin at 4°C for 1 h. The resin was washed with wash buffer (1.5 M NaCl, 50 mM Tris–HCl, 10% glycerol, 20 mM imidazole, pH 8.0), and the target protein was eluted with elution buffer (1.5 M NaCl, 50 mM Tris–HCl, 10% glycerol, 240 mM imidazole, pH 8.0). The eluate was pooled and incubated with ULP1 protease at 4°C for 1 h to remove the SUMO tag. Protein purity and cleavage were assessed by SDS–PAGE. The protein sample was concentrated to 2 mg/mL using a centrifugal concentrator, aliquoted into 50–100 μL portions, flash-frozen in liquid nitrogen, and stored at −80°C. The wild-type hCTPS1 was purified as described previously.[5]

### Negative-stain electron microscopy

1μM HpCTPS protein with diverse ligands was dissolved in a buffer containing 25 mM Tris HCl, 150 mM NaCl, pH6.0/8.0 and 10 mM MgCl2, 10 mM DTT to form filaments. Samples for negative-stain EM were prepared by loading 3.5-6 μl hCTPS1 to hydrophilic carbon-coated grids (400mech, Zhongjingkeyi Technology Co., China) and staining with 0.1%-0.15% uranyl formate. Solution systems were incubated alternately at 23.5 for 30-50 min. Imaging was on a 120 kV microscope (Talos L120C, ThermoFisher, USA) with an Eagle 4 K× 4 K CCD camera system (Ceta CMOS, ThermoFisher, USA) and images were acquired at 57,000× magnification.

### Cryo-EM sample preparation and data collection

To prepare samples for cryo-EM, HpCTPS1 was applied to glow-discharge amorphous alloy film (No. M01-Au300-R1.2/1.3) and blotted 2.7-3 μl for 3 times, then plunged into liquid ethane using a FEI Vitrobot (4 temperature, 3-3.5 s blotting time, 5 s waiting time, 0 to 1 blot force). For preparing the CTP-binding hCTPS1 sample, 5 μM hCTPS1 protein was incubated in the buffer with 2 mM ATP, 2mM GTP, 2mM UTP, 0.6 μM DON, 25 mM Tris HCl and 150 mM NaCl.

Solution systems were incubated alternately at 23.5 for 45 min. Images were taken with a Gatan K3 summit camera on a FEI Titan Krios electron microscope operated at 300 kV. The magnification was 29,000× in super-resolution mode with the defocus rage −1.5 to −2.5 μm and a pixel size of 0.41 Å. The total dose was 60 electrons/Å2 subdivided into 40 frames at 2.4-s exposure using SerialEM. The wild-type hCTPS1 sample was prepare as described previously.[5]

### Cryo-EM Data Processing

Moview were dose-weighted, aligned and summed by MotionCor2 through Cryospace. CTF parameters were assessed by CTFFIND4. Respectively, 95,054 particles were automatically picked and performed 2-dimensional (2D) classification. After 2-dimensional and 3-dimensional (3D) classification, particles were selected for the 3D refinement to generate final maps. CTF refinement and Bayesian polishing were applied to each particle. Finally, we constructed maps with high resolution.

### Model Building and Refinement

HpCTPS and hCTPS1 monomer model from AlphaFold was applied for the initial models. The tetramer models were generated and docked into the electron density map by Cryosparc, Chimera v.1.16. and ChimeraX Manual adjustment and rebuilding were performed with Web-coot[28]. Phenix was used to achieve real space refinements. All figures were generated using Graphpad, UCSF Chimera, ChimeraX and Phenix[29, 30].

### HpCTPS enzyme assay

Purified CTPS protein was incubated in reaction buffer containing 100 mM NaCl, 50 mM Tris-HCl (pH 8 or 6), 2 mM ATP, 2 mM UTP, 0.2 mM GTP, and 10 mM MgCl₂ for 15 min at 37 °C. The reaction was initiated by adding pre-warmed glutamine to a final concentration of 10 mM. The protein-free solution containing equal concentrations of ligands was used as the control group. The absorbance of each reaction mixture was monitored at 291 nm using a SpectraMax i3 microplate reader as a readout for CTP production. Measurements were acquired at 10 s intervals until the absorbance reached a plateau.

## Data availability

The structure data accession codes are EMD-80743 / PDB-26LJ and EMD-81278 / PDB-27NF.

## Acknowledgments

EM data were collected at Bio-Electron Microscopy Facility of ShanghaiTech University. We thank the Molecular and Cell Biology Core Facility (MCBCF) at the School of Life Science and Technology, ShanghaiTech University, Bio-Electron Microscopy Facility of ShanghaiTech University and Shanghai Frontiers Science Center for Biomacromolecules and Precision Medicine for providing technical support. This work was supported by grants from: Ministry of Science and Technology of China (No. 2021YFA0804700) and National Natural Science Foundation of China (Grant Nos. 32370744 and 32350710195) for grants to J.L.L.

## Author contributions

C.J.G and J.L.L initiated the project. X.B and L. X. performed protein expression, purification and the functional assays. X.B and L. X. prepared samples for EM studies, collected cryo-EM data, the cryo-EM data processing, model building, structure refinement, analyzed experiments, visualized results and wrote the initial manuscript. J.L.L revised manuscript, obtained the funding and supervised the project.

