## Supplementary info for "Horizontal Filaments of *Helicobacter pylori* CTP Synthase"

*Correspondence: Ji-Long Liu; email: liujl3@shanghaitech.edu.cn


#### Supplementary info

**Supplementary Tables S1**

**Supplementary Figures S1-S6**

### Table S1. Cryo-EM data collection and model refinement.

| | HpCTPS s-state | hCTPS1 s-state |
|---|---|---|
| Data collection | | |
| EM equipment | Titan Krios | Titan Krios |
| Detector | K3 camera | K3 camera |
| Magnification | 29,000× | 29,000× |
| Voltage (kV) | 300 | 300 |
| Electron exposure ((e－/Å2)) | 60 | 60 |
| Defocus range(μm) | -1.5 to -2.5 | -1.5 to -2.5 |
| Pixel size(Å) | 0.82 | 0.82 |
| Symmetry imposed | D2 | D2 |
| Number of collected movies | 1248 | 9975 |
| Initial particle images (no.) | 1871991 | 22489298 |
| Final particle images (no.) | 258760 | 606346 |
| Map resolution (Å) | 2.65 | 2.57 |
| FSC threshold | 0.143 | 0.143 |
| Map resolution range (Å) | 2.6-3.2 | 2.1-3.1 |
| Refinement | | |
| Initial model used (PDB code) | | |
| Map sharpening B-factor(Å2) | -120 | -120 |
| Model composition | | |
| Non-hydrogen atoms | 17028 | 9975 |
| Protein residues | 2152 | 2364 |
| Ligands | 5ZL, GTP, UTP, DON | 5ZL, GTP, UTP, DON |
| Water | 0 | 32 |
| Ions | 8 | 16 |
| B factors(Å2) | | |
| Protein | 0.00/77.28/33.34 | 0.00/63.44/26.70 |
| Ligand | 9.85/41.72/26.93 | 10.19/17.15/12.61 |
| Water | - | 5.24/14.55/9.05 |
| R.m.s. deviations | | |
| Bond lengths (Å) | 0.002 | 0.0004 |
| Bond angles (°) | 0.574 | 0.576 |
| Validation | | |
| MolProbity score | 1.59 | 1.56 |
| Clashscore | 6 | 12 |
| Poor rotamers (%) | 0 | 0.2 |
| Ramachandran plot | | |
| Favored (%) | 98.13 | 97.98 |
| Allowed (%) | 1.69 | 2.02 |
| Disallowed (%) | 0.19 | 0.00 |

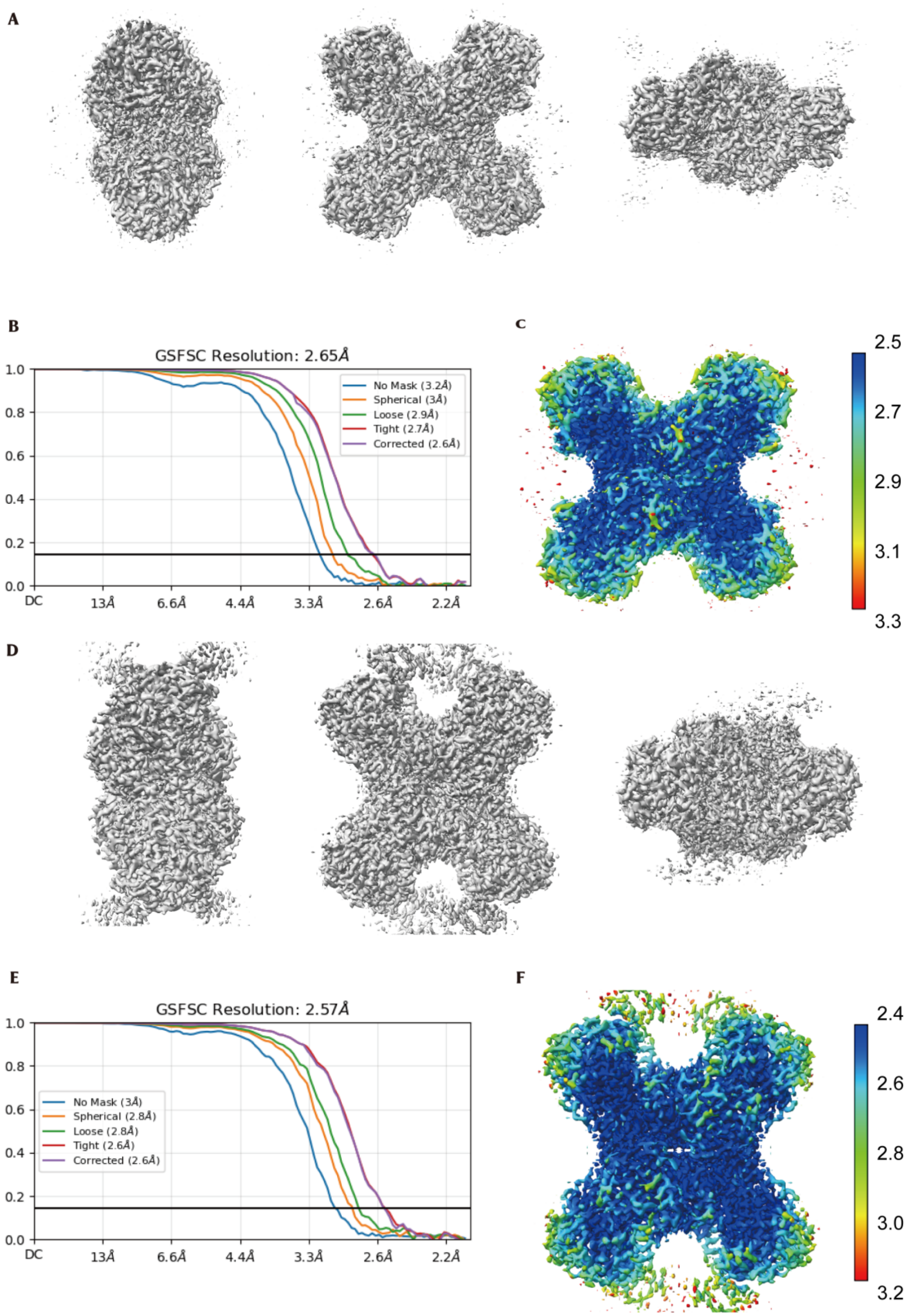

A
B
GSFSC Resolution: 2.65Å
1.0
0.8
0.6
0.4
0.2
0.0
DC
13Å
6.6Å
4.4Å
3.3Å
2.6Å
2.2Å
No Mask (3.2Å)
Spherical (3Å)
Loose (2.9Å)
Tight (2.7Å)
Corrected (2.6Å)
C
2.5
2.7
2.9
3.1
3.3
D
E
GSFSC Resolution: 2.57Å
1.0
0.8
0.6
0.4
0.2
0.0
DC
13Å
6.6Å
4.4Å
3.3Å
2.6Å
2.2Å
No Mask (3Å)
Spherical (2.8Å)
Loose (2.8Å)
Tight (2.6Å)
Corrected (2.6Å)
F
2.4
2.6
2.8
3.0
3.2

**Figure S1. Statistics of the final density maps of the HpCTPS1 and hCTPS1 s-state tetramer.**

(A) Three views of the final HpCTPS tetramer model. (B) Gold-standard FSC curve of the final density maps of the HpCTPS1 bound with substrates model. (C) Local resolution map of the HpCTPS s-state tetramer 3D refinement density map. (D) Three views of the final hCTPS1 tetramer model. (E) Gold-standard FSC curve of the final density maps of the hCTPS1 bound with substrates model. (F) Local resolution map of the hCTPS1 s-state tetramer 3D refinement density map.

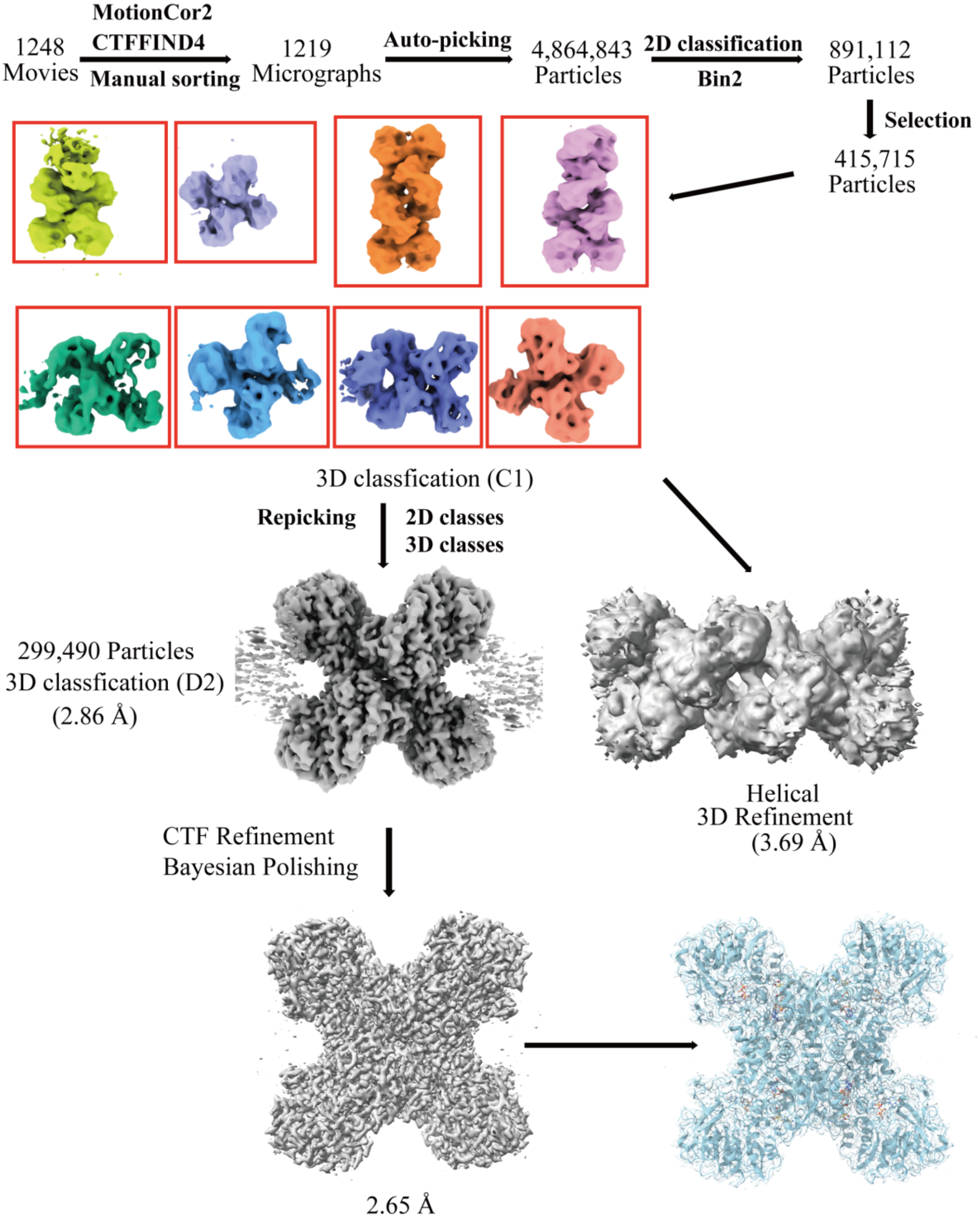

1248 Movies
MotionCor2
CTFFIND4
Manual sorting
1219 Micrographs
Auto-picking
4,864,843 Particles
2D classification
Bin2
891,112 Particles
Selection
415,715 Particles
3D classfication (C1)
Repicking
2D classes
3D classes
299,490 Particles
3D classfication (D2)
(2.86 Å)
Helical
3D Refinement
(3.69 Å)
CTF Refinement
Bayesian Polishing
2.65 Å

**Figure S2. Image processing work flow of substrates-binding HpCTPS tetramer.**

We collected 4,864,483 particles from 1248 micrographs while kept 415,715 particles for single particle refinement and helical refinement after 2D classification. After 3D classification, 3D refinement and correction, final map and model was generated through several reconstructions.

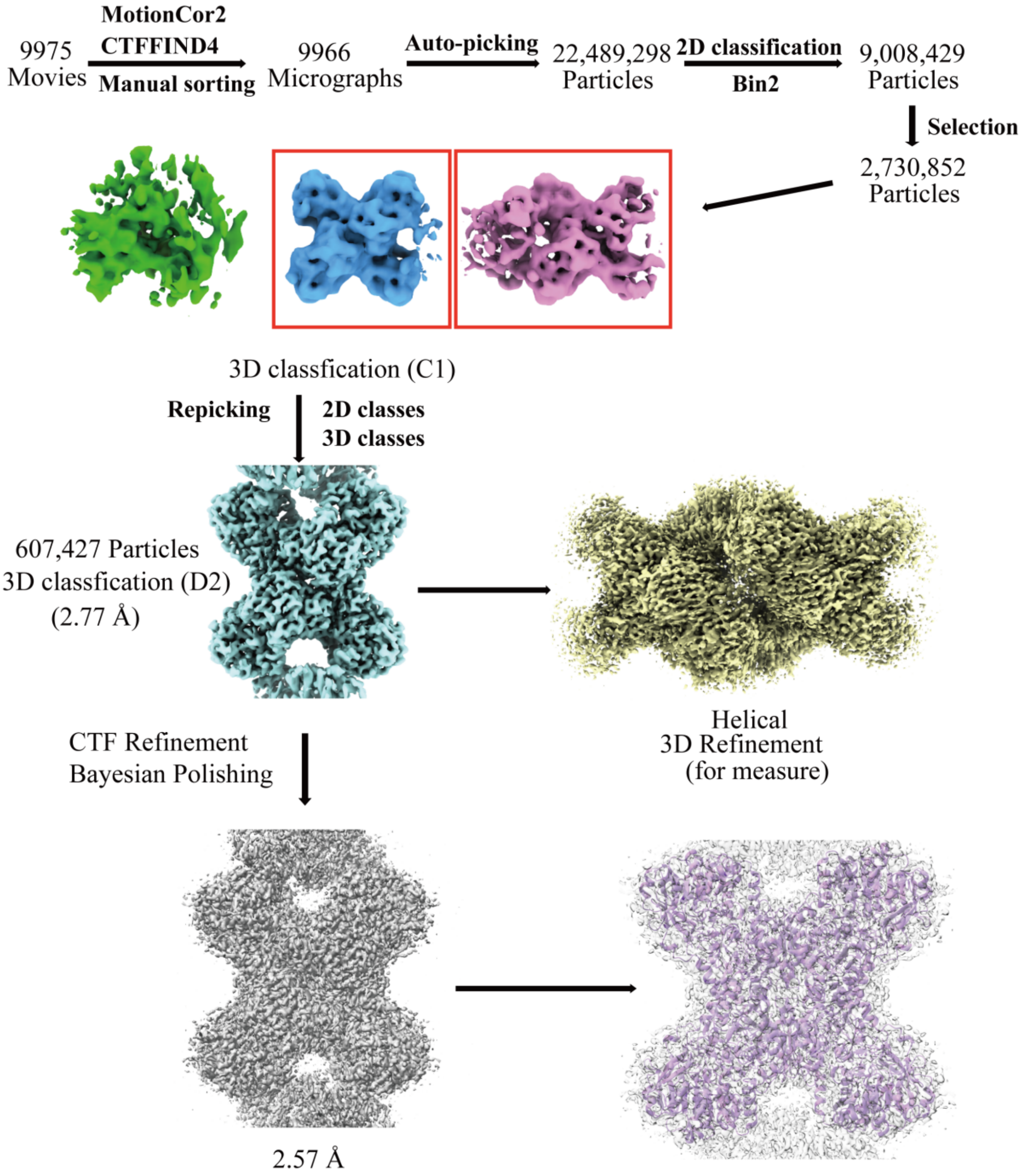

9975 Movies
MotionCor2
CTFFIND4
Manual sorting
9966 Micrographs
Auto-picking
22,489,298 Particles
2D classification
Bin2
9,008,429 Particles
Selection
2,730,852 Particles
3D classfication (C1)
Repicking
2D classes
3D classes
607,427 Particles
3D classfication (D2)
(2.77 Å)
Helical
3D Refinement
(for measure)
CTF Refinement
Bayesian Polishing
2.57 Å

**Figure S3. Image processing work flow of substrates-binding hCTPS1 tetramer.**
We collected 22,489,298 particles from 9966 micrographs while kept 2,730,852 particles for single particle refinement and helical refinement after 2D classification. After 3D classification, 3D refinement and correction, final map and model was generated through several reconstructions.

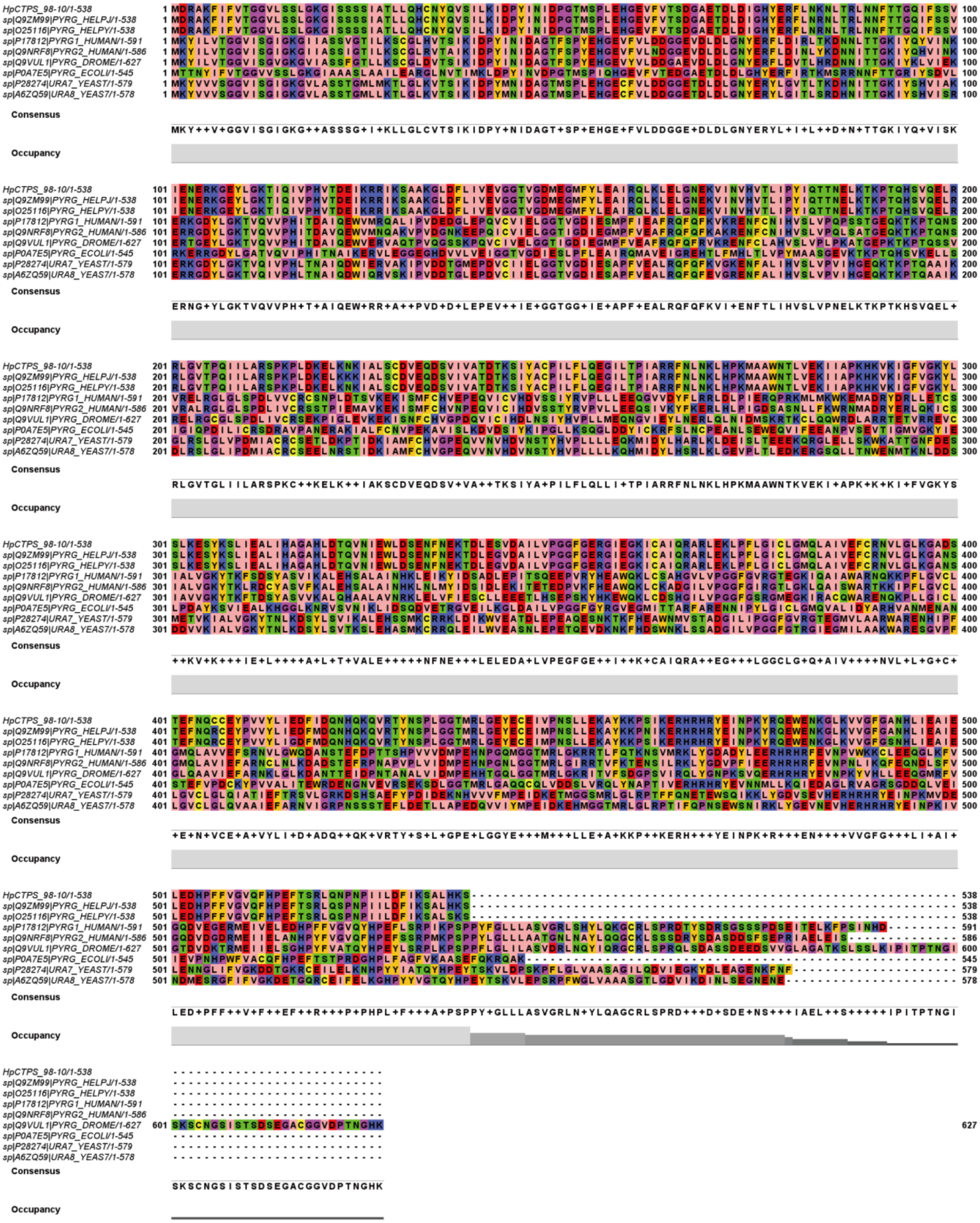

HpCTPS_98-10/1-538 1 MDRAKFIFVTGGVLSSLGKGISSSSIATLLQHCNYQVSILKIDPYINIDPGTMSPLEHGEVFVTSDGAETDLDIGHYERFLNKNLTRLNNFTTGQIFSSV 100
sp|Q9ZM99|PYRG_HELPJ/1-538 1 MDRAKFIFVTGGVLSSLGKGISSSSIATLLQHCNYQVSILKIDPYINIDPGTMSPLEHGEVFVTSDGAETDLDIGHYERFLNRNLTRLNNFTTGQIFSSV 100
sp|O25116|PYRG_HELPY/1-538 1 MDRAKFIFVTGGVLSSLGKGISSSSIATLLQHCNYQVSILKIDPYINIDPGTMSPLEHGEVFVTSDGAETDLDIGHYERFLNRNLTRLNNFTTGQIFSSV 100
sp|P17812|PYRG1_HUMAN/1-591 1 MKYILVTGGVISGIGKGIIASSVGTILKSCGLHVTSIKIDPYINIDAGTFSPYEHGEVFVLDDGGEVDLDLGNYERFLDIRLTKDNNLTTGKIYQYVINK 100
sp|Q9NRF8|PYRG2_HUMAN/1-586 1 MKYILVTGGVISGIGKGIIASSIGTILKSCGLRVTAIKIDPYINIDAGTFSPYEHGEVFVLNDGGEVDLDLGNYERFLDINLYKDNNITTGKIYQHVINK 100
sp|Q9VUL1|PYRG_DROME/1-627 1 MKYILVTGGVISGVGKGVIASSFGTLLKSCGLDVTSIKIDPYINIDAGTFSPYEHGEVYVLDDGAEVDLDLGNYERFLDVTLHRDNNITTGKIYKLVIEK 100
sp|P0A7E5|PYRG_ECOLI/1-545 1 MTTNYIFVTGGVVSSLGKGIAAASLAAILEARGLNVTIMKLDPYINVDPGTMSPIQHGEVFVTEDGAETDLDLGHYERFIRTKMSRRNNFTTGRIYSDVL 100
sp|P28274|URA7_YEAST/1-579 1 MKYVVVSGGVISGIGKGVLASSTGMLMKTLGLKVTSIKIDPYMNIDAGTMSPLEHGECFVLDDGGETDLDLGNYERYLGVTLTKDHNITTGKIYSHVIAK 100
sp|A6ZQ59|URA8_YEAS7/1-578 1 MKYVVVSGGVISGIGKGVLASSTGMLLKTLGLKVTSIKIDPYMNIDAGTMSPLEHGECFVLDDGGETDLDLGNYERYLGITLSRDHNITTGKIYSHVISR 100
Consensus MKY++V+GGVISGIGKG++ASSSG+I+KLLGLCVTSIKIDPY+NIDAGT+SP+EHGE+FVLDDGGE+DLDLGNYERYL+I+L++D+N+TTGKIYQ+VISK
Occupancy
HpCTPS_98-10/1-538 101 IENERKGEYLGKTIQIVPHVTDEIKRRIKSAAKGLDFLIVEVGGTVGDMEGMFYLEAIRQLKLELGNEKVINVHVTLIPYIQTTNELKTKPTQHSVQELR 200
sp|Q9ZM99|PYRG_HELPJ/1-538 101 IENERKGEYLGKTIQIVPHVTDEIKRRIKSAAKGLDFLIVEVGGTVGDMEGMFYLEAIRQLKLELGNEKVINVHVTLIPYIQTTNELKTKPTQHSVQELR 200
sp|O25116|PYRG_HELPY/1-538 101 IENERKGEYLGKTIQIVPHVTDEIKRRIKSAAKGLDFLIVEVGGTVGDMEGMFYLEAIRQLKLELGNEKVINVHVTLIPYIQTTNELKTKPTQHSVQELR 200
sp|P17812|PYRG1_HUMAN/1-591 101 ERKGDYLGKTVQVVPHITDAIQEWVMRQALIPVDEDGLEPQVCVIELGGTVGDIESMPFIEAFRQFQFKVKRENFCNIHVSLVPQPSSTGEQKTKPTQNS 200
sp|Q9NRF8|PYRG2_HUMAN/1-586 101 ERRGDYLGKTVQVVPHITDAVQEWVMNQAKVPVDGNKEEPQICVIELGGTIGDIEGMPFVEAFRQFQFKAKRENFCNIHVSLVPQLSATGEQKTKPTQNS 200
sp|Q9VUL1|PYRG_DROME/1-627 101 ERTGEYLGKTVQVVPHITDAIQEWVERVAQTPVQGSSKPQVCIVELGGTIGDIEGMPFVEAFRQFQFRVKRENFCLAHVSLVPLPKATGEPKTKPTQSSV 200
sp|P0A7E5|PYRG_ECOLI/1-545 101 RKERRGDYLGATVQVIPHITNAIKERVLEGGEGHDVVLVEIGGTVGDIESLPFLEAIRQMAVEIGREHTLFMHLTLVPYMAASGEVKTKPTQHSVKELLS 200
sp|P28274|URA7_YEAST/1-579 101 ERKGDYLGKTVQIVPHLTNAIQDWIERVAKIPVDDTGMEPDVCIIELGGTVGDIESAPFVEALRQFQFKVGKENFALIHVSLVPVIHGEQKTKPTQAAIK 200
sp|A6ZQ59|URA8_YEAS7/1-578 101 ERRGDYLGKTVQIVPHLTNAIQDWIQRVSKIPVDDTGLEPDVCIIELGGTVGDIESAPFVEALRQFQFEVGRENFALIHVSLVPVIHGEQKTKPTQAAIK 200
Consensus ERNG+YLGKTVQVVPH+T+AIQEW+RR+A++PVD+D+LEPEV++IE+GGTGG+IE+APF+EALRQFQFKVI+ENFTLIHVSLVPNELKTKPTKHSVQEL+
Occupancy
HpCTPS_98-10/1-538 201 RLGVTPQIILARSPKPLDKELKNKIALSCDVEQDSVIVATDTKSIYACPILFLQEGILTPIARRFNLNKLHPKMAAWNTLVEKIIAPKHKVKIGFVGKYL 300
sp|Q9ZM99|PYRG_HELPJ/1-538 201 RLGVTPQIILARSPKPLDKELKKKIALSCDVEQDSVIVATDTKSIYACPILFLQEGILTPIARRFNLNKLHPKMAAWNTLVEKIIAPKHKVKIGFVGKYL 300
sp|O25116|PYRG_HELPY/1-538 201 RLGVTPQIILARSPKPLDKELKNKIALSCDVEQDSVIVATDTKSIYACPILFLQEGILTPIARRFNLNKLHPKMAAWNTLVEKIIAPKHKVKIGFVGKYL 300
sp|P17812|PYRG1_HUMAN/1-591 201 VRELRGLGLSPDLVVCRCSNPLDTSVKEKISMFCHVEPEQVICVHDVSSIYRVPLLLEEQGVVDYFLRRLDLPIERQPRKMLMKWKEMADRYDRLLETCS 300
sp|Q9NRF8|PYRG2_HUMAN/1-586 201 VRALRGLGLSPDLIVCRSSTPIEMAVKEKISMFCHVNPEQVICIHDVSSTYRVPVLLEEQSIVKYFKERLHLPIGDSASNLLFKWRNMADRYERLQKICS 300
sp|Q9VUL1|PYRG_DROME/1-627 201 RELRGCGLSPDLIVCRSEKPIGLEVKEKISNFCHVGPDQVICIHDLNSIYHVPLLMEQNGVIEYLNERLQLNIDMSKRTKCLQQWRDLARRTETVRREVC 300
sp|P0A7E5|PYRG_ECOLI/1-545 201 IGIQPDILICRSDRAVPANERAKIALFCNVPEKAVISLKDVDSIYKIPGLLKSQGLDDYICKRFSLNCPEANLSEWEQVIFEEANPVSEVTIGMVGKYIE 300
sp|P28274|URA7_YEAST/1-579 201 GLRSLGLVPDMIACRCSETLDKPTIDKIAMFCHVGPEQVVNVHDVNSTYHVPLLLLEQKMIDYLHARLKLDEISLTEEEKQRGLELLSKWKATTGNFDES 300
sp|A6ZQ59|URA8_YEAS7/1-578 201 DLRSLGLIPDMIACRCSEELNRSTIDKIAMFCHVGPEQVVNVHDVNSTYHVPLLLLKQHMIDYLHSRLKLGEVPLTLEDKERGSQLLTNWENMTKNLDDS 300
Consensus RLGVTGLIILARSPKC++KELK++IAKSCDVEQDSV+VA++TKSIYA+PILFLQLLI+TPIARRFNLNKLHPKMAAWNTKVEKI+APK+K+KI+FVGKYS
Occupancy
HpCTPS_98-10/1-538 301 SLKESYKSLIEALIHAGAHLDTQVNIEWLDSENFNEKTDLESVDAILVPGGFGERGIEGKICAIQRARLEKLPFLGICLGMQLAIVEFCRNVLGLKGADS 400
sp|Q9ZM99|PYRG_HELPJ/1-538 301 SLKESYKSLIEALIHAGAHLDTQVNIEWLDSENFNEKTDLEGVDAILVPGGFGERGIEGKICAIQRARLEKLPFLGICLGMQLAIVEFCRNVLGLKGANS 400
sp|O25116|PYRG_HELPY/1-538 301 SLKESYKSLIEALIHAGAHLDTQVNIEWLDSENFNEKTDLEGVDAILVPGGFGERGIEGKICAIQRARLEKLPFLGICLGMQLAIVEFCRNVLGLKGANS 400
sp|P17812|PYRG1_HUMAN/1-591 301 IALVGKYTKFSDSYASVIKALEHSALAINHKLEIKYIDSADLEPITSQEEPVRYHEAWQKLCSAHGVLVPGGFGVRGTEGKIQAIAWARNQKKPFLGVCL 400
sp|Q9NRF8|PYRG2_HUMAN/1-586 301 IALVGKYTKLRDCYASVFKALEHSALAINHKLNLMYIDSIDLEKITETEDPVKFHEAWQKLCKADGILVPGGFGIRGTLGKLQAISWARTKKIPFLGVCL 400
sp|Q9VUL1|PYRG_DROME/1-627 301 IAVVGKYTKFTDSYASVVKALQHAALAVNRKLELVFIESCLLEEETLHSEPSKYHKEWQKLCDSHGILVPGGFGSRGMEGKIRACQWARENQKPLLGICL 400
sp|P0A7E5|PYRG_ECOLI/1-545 301 LPDAYKSVIEALKHGGLKNRVSVNIKLIDSQDVETRGVEILKGLDAILVPGGFGYRGVEGMITTARFARENNIPYLGICLGMQVALIDYARHVANMENAN 400
sp|P28274|URA7_YEAST/1-579 301 METVKIALVGKYTNLKDSYLSVIKALEHSSMKCRRKLDIKWVEATDLEPEAQESNKTKFHEAWNMVSTADGILIPGGFGVRGTEGMVLAARWARENHIPF 400
sp|A6ZQ59|URA8_YEAS7/1-578 301 DDVVKIALVGKYTNLKDSYLSVTKSLEHASMKCRRQLEILWVEASNLEPETQEVDKNKFHDSWNKLSSADGILVPGGFGTRGIEGMILAAKWARESGVPF 400
Consensus ++KV+K+++IE+L++++A+L+T+VALE+++++NFNE+++LELEDA+LVPEGFGE++I++K+CAIQRA++EG+++LGGCLG+Q+AIV++++NVL+L+G+C+
Occupancy
HpCTPS_98-10/1-538 401 TEFNQCCEYPVVYLIEDFIDQNHQKQVRTYNSPLGGTMRLGEYECEIVPNSLLEKAYKKPSIKERHRHRYEINPKYRQEWENKGLKVVGFGANHLIEAIE 500
sp|Q9ZM99|PYRG_HELPJ/1-538 401 TEFNQRCEYPVVYLIEDFMDQNHQKQVRTYNSPLGGTMRLGEYECEIMPNSLLEKAYKKPNIKERHRHRYEINPKYRQEWENKGLKVVGFGANHLIEAIE 500
sp|O25116|PYRG_HELPY/1-538 401 TEFNQRCEYPVVYLIGDFMDQNHQKQVRTYNSPLGGTMRLGEYECEIMPNSLLEKAYKKPSIKERHRHRYEINPKYRQEWENKGLKVVGFGSNHLIEAIE 500
sp|P17812|PYRG1_HUMAN/1-591 401 GMQLAVVEFSRNVLGWQDANSTEFDPTTSHPVVVDMPEHNPGQMGGTMRLGKRRTLFQTKNSVMRKLYGDADYLEERHRHRFEVNPVWKKCLEEQGLKFV 500
sp|Q9NRF8|PYRG2_HUMAN/1-586 401 GMQLAVIEFARNCLNLKDADSTEFRPNAPVPLVIDMPEHNPGNLGGTMRLGIRRTVFKTENSILRKLYGDVPFIEERHRHRFEVNPNLIKQFEQNDLSFV 500
sp|Q9VUL1|PYRG_DROME/1-627 401 GLQAAVIEFARNKLGLKDANTTEIDPNTANALVIDMPEHHTGQLGGTMRLGKRITVFSDGPSVIRQLYGNPKSVQERHRHRYEVNPKYVHLLEEQGMRFV 500
sp|P0A7E5|PYRG_ECOLI/1-545 401 STEFVPDCKYPVVALITEWRDENGNVEVRSEKSDLGGTMRLGAQQCQLVDDSLVRQLYNAPTIVERHRHRYEVNNMLLKQIEDAGLRVAGRSGDDQLVEI 500
sp|P28274|URA7_YEAST/1-579 401 LGVCLGLQIATIEFTRSVLGRKDSHSAEFYPDIDEKNHVVVFMPEIDKETMGGSMRLGLRPTFFQNETEWSQIKKLYGDVSEVHERHRHRYEINPKMVDE 500
sp|A6ZQ59|URA8_YEAS7/1-578 401 LGVCLGLQVAAIEFARNVIGRPNSSSTEFLDETLLAPEDQVVIYMPEIDKEHMGGTMRLGLRPTIFQPNSEWSNIRKLYGEVNEVHERHRHRYEINPKIV 500
Consensus +E+N+VCE+A+VYLI+D+ADQ++QK+VRTY+S+L+GPE+LGGYE+++M+++LLE+A+KKP++KERH+++YEINPK+R+++EN++++VVGFG+++LI+AI+
Occupancy
HpCTPS_98-10/1-538 501 LEDHPFFVGVQFHPEFTSRLQNPNPIILDFIKSALHKS-------------------------------------------------------------- 538
sp|Q9ZM99|PYRG_HELPJ/1-538 501 LEDHPFFVGVQFHPEFTSRLQSPNPIILDFIKSALHKS-------------------------------------------------------------- 538
sp|O25116|PYRG_HELPY/1-538 501 LEDHPFFVGVQFHPEFTSRLQSPNPIILDFIKSALSKS-------------------------------------------------------------- 538
sp|P17812|PYRG1_HUMAN/1-591 501 GQDVEGERMEIVELEDHPFFVGVQYHPEFLSRPIKPSPPYFGLLLASVGRLSHYLQKGCRLSPRDTYSDRSGSSSPDSEITELKFPSINHD--------- 591
sp|Q9NRF8|PYRG2_HUMAN/1-586 501 GQDVDGDRMEIIELANHPYFVGVQFHPEFSSRPMKPSPPYLGLLLAATGNLNAYLQQGCKLSSSDRYSDASDDSFSEPRIAELEIS-------------- 586
sp|Q9VUL1|PYRG_DROME/1-627 501 GTDVDKTRMEIIELSGHPYFVATQYHPEYLSRPLKPSPPFLGLILASVDRLNQYIQRGCRLSPRQLSDASSDEEDSVVGLAGATKSLSSLKIPITPTNGI 600
sp|P0A7E5|PYRG_ECOLI/1-545 501 IEVPNHPWFVACQFHPEFTSTPRDGHPLFAGFVKAASEFQKRQAK------------------------------------------------------- 545
sp|P28274|URA7_YEAST/1-579 501 LENNGLIFVGKDDTGKRCEILELKNHPYYIATQYHPEYTSKVLDPSKPFLGLVAASAGILQDVIEGKYDLEAGENKFNF--------------------- 579
sp|A6ZQ59|URA8_YEAS7/1-578 501 NDMESRGFIFVGKDETGQRCEIFELKGHPYYVGTQYHPEYTSKVLEPSRPFWGLVAAASGTLGDVIKDINLSEGNENE---------------------- 578
Consensus LED+PFF++V+F++EF++R+++P+PHPL+F+++A+PSPPY+GLLLASVGRLN+YLQAGCRLSPRD+++D+SDE+NS+++IAEL++S+++++IPITPTNGI
Occupancy
HpCTPS_98-10/1-538 ---------------------------
sp|Q9ZM99|PYRG_HELPJ/1-538 ---------------------------
sp|O25116|PYRG_HELPY/1-538 ---------------------------
sp|P17812|PYRG1_HUMAN/1-591 ---------------------------
sp|Q9NRF8|PYRG2_HUMAN/1-586 ---------------------------
sp|Q9VUL1|PYRG_DROME/1-627 601 SKSCNGSISTSDSEGACGGVDPTNGHK 627
sp|P0A7E5|PYRG_ECOLI/1-545 ---------------------------
sp|P28274|URA7_YEAST/1-579 ---------------------------
sp|A6ZQ59|URA8_YEAS7/1-578 ---------------------------
Consensus SKSCNGSISTSDSEGACGGVDPTNGHK
Occupancy

**Figure S4. Align of CTPS sequences of various species.**

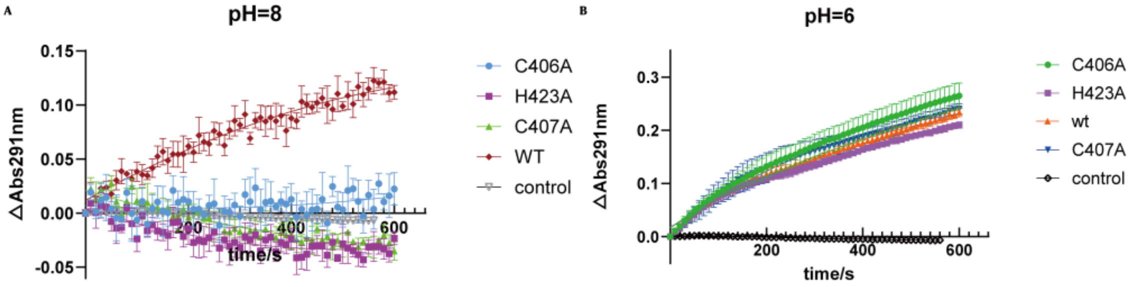

A
pH=8
△Abs291nm
0.15
0.10
0.05
0.00
-0.05
200
400
600
time/s
C406A
H423A
C407A
WT
control
B
pH=6
△Abs291nm
0.3
0.2
0.1
0.0
200
400
600
time/s
C406A
H423A
wt
C407A
control

**Figure S5. CTP enzyme assay for wild-type and mutant HpCTPS.**

(A) Kinetic curves HpCTPS enzyme assay at pH8. (B) Kinetic curves HpCTPS enzyme assay at pH6.

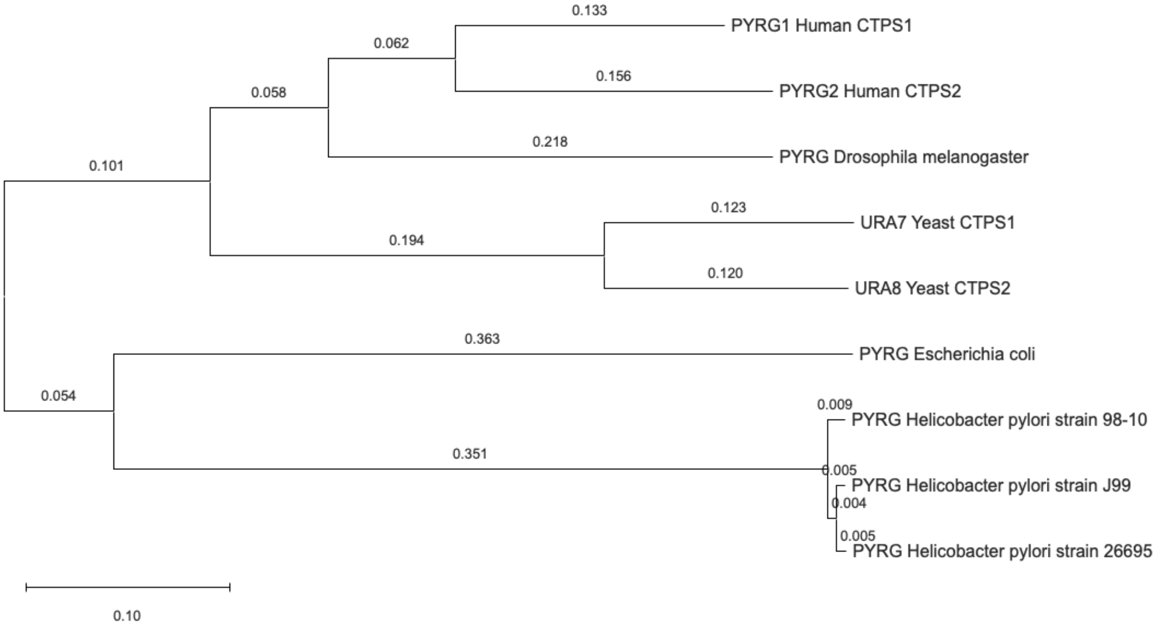

0.133
PYRG1 Human CTPS1
0.062
0.156
PYRG2 Human CTPS2
0.058
0.218
PYRG Drosophila melanogaster
0.101
0.123
URA7 Yeast CTPS1
0.194
0.120
URA8 Yeast CTPS2
0.363
PYRG Escherichia coli
0.054
0.009
PYRG Helicobacter pylori strain 98-10
0.351
0.005
PYRG Helicobacter pylori strain J99
0.004
0.005
PYRG Helicobacter pylori strain 26695
0.10

**Figure S6. Phylogenetic relationship analysis of CTPS.**

The phylogenetic tree show the evolutionary trajectory via 9 CTPS, especially the CTPS of human and model organisms. HpCTPS forms a distinct clade separate from eukaryotic and other bacterial orthologs. Strain 98-10 (East Asian), J99 (West African), 26695 (Europe) are consisted. The scale bar of genetic distance is 0.10. HpCTPS strains (98-10, J99, and 26695) cluster tightly together (branch lengths 0.004-0.009), indicating high sequence conservation among H. pylori isolates.
